# Linking predicted seascape connectivity, environmental conditions and spatial structure to cockle distribution in a coastal sound

**DOI:** 10.64898/2026.12.01.770589

**Authors:** Federico Maioli, Ane Pastor Rollan, Pedro S. Freitas, Camille Saurel, Isabelle Johansson, Martin Lindegren, Flemming Thorbjørn Hansen

**Affiliations:** Section for Ocean Science and Technology, DTU Aqua, Technical University of Denmark, 2800 Kgs. Lyngby, Denmark; Section for Coastal Ecology, DTU Aqua, Technical University of Denmark, 2800 Kgs. Lyngby, Denmark; Environmental Solutions, DHI A/S, 2970 Hørsholm, Denmark

**Keywords:** Larval connectivity, Species distribution model, Biophysical dispersal model, *Cerastoderma* spp., Habitat suitability, Limnorden

## Abstract

Species distribution models (SDMs) for marine invertebrates with pelagic larvae typically rely on environmental predictors, implicitly assuming that larvae reach all suitable habitat. Yet larval supply varies in space, and whether it adds to habitat in explaining occurrence and abundance has rarely been tested. To address this, we quantified the contributions of habitat, larval supply and spatial structure to the occurrence and biomass of cockles (*Cerastoderma* spp.) in the Limfjorden, Denmark. We combined 8,378 stations from three surveys (2018–2025) with environmental predictors from a coupled hydrodynamic–biogeochemical model and connectivity metrics describing predicted larval supply from a biophysical larval dispersal model. We compared two-part spatial SDMs with and without environmental and connectivity predictors, accounting for gear differences in detection, using AIC and spatially blocked cross-validation. Simulated larvae reached nearly every surveyed station, yet cockles occurred at only 18% of them. Occurrence was structured by habitat. It peaked at about 7 m depth, followed the fjord’s salinity–temperature gradient, and declined with bottom shear stress. Predicted larval supply modestly improved predictions of occurrence, but cockles were less likely to occur where supply was highest, which was largely in poorer habitat. Among occupied beds, biomass varied among years and was lower after more intensive fishing and where low oxygen was frequent, with only a weak association with larval supply. At the scale of the fjord, larval supply did not limit cockle distribution. Whether larval supply matters at finer spatial and temporal scales remains to be tested.

## 1. INTRODUCTION

Cockles (*Cerastoderma* spp.) are among the most abundant and heavily exploited bivalves of European estuaries and coastal lagoons (Malham et al. 2012). They filter organic matter from the water column, rework and stabilise surface sediments, and are important prey for shorebirds, crabs and demersal fish (Carss et al. 2020). Commercial cockle fisheries operate across much of Europe, and almost all harvest cockles from natural beds rather than from culture, so they depend on natural recruitment (Carss et al. 2020). In the Limfjorden, Denmark, a cockle fishery has developed only in the last decade, and unlike almost all European cockle fisheries, which exploit intertidal flats, it operates in sublittoral waters deeper than 3 m (Freitas et al. 2024a). Managing this fishery, and identifying where and how fast depleted cockle beds might recover, requires understanding what determines where cockles occur and how much biomass they can support.

The distribution and recruitment of a benthic invertebrate with a pelagic larval stage depends on a sequence of processes. Adults must spawn, and larvae must survive transport to a site, settle, and subsequently survive the post-settlement period (Pineda et al. 2009). Currents carry larvae unevenly, and conditions during the pelagic phase affect their growth and survival, so sites differ in how many larvae they receive (Cowen & Sponaugle 2009). Larval behaviour and small-scale physical and chemical processes can further decouple settlement from larval supply (Pineda et al. 2010). Hence, if post-settlement mortality is high, the distribution of recruits may in turn depart from the initial settlement pattern (Gosselin & Qian 1997, Hunt & Scheibling 1997).

Correlative species distribution models (SDMs) typically capture only the last part of this sequence. They relate occurrence or biomass to the environmental conditions at a site (Robinson et al. 2011), and contain no information on whether larvae reach it. They therefore assume, implicitly, that larvae arrive at every environmentally suitable location and that larval supply does not limit their distribution (Barve et al. 2011). Yet larvae spend only days to weeks in the water column, and currents may not carry them to every suitable site.

Beyond its scientific interest, this distinction has direct management consequences. If larval supply limits occupancy, habitat-only models will predict suitable but unoccupied locations, thus overestimating the area available for recovery and potentially directing restoration towards sites that few larvae reach (Lipcius et al. 2015). If instead larvae reach all suitable habitat, habitat-only models are adequate, and effort is better spent on habitat condition and on protecting overall spawning biomass than on raising supply to particular areas (Schulte et al. 2009).

Testing the assumption requires spatially explicit estimates of larval supply. Biophysical dispersal models provide relative estimates by simulating larval transport from ocean circulation, larval traits and behaviour, and the distribution of suitable habitat (DeAngelis & Mooij 2005, Treml et al. 2015). The simulated exchange of larvae among sites, hereafter connectivity, can be represented as a network in which sites are nodes and larval transfers are directed, weighted links (Treml et al. 2008). Graph theory then provides node-level metrics that describe the larval supply a site is predicted to receive, its contribution to export, and its position within the network (Kininmonth et al. 2019, Pastor et al. 2023). These metrics describe relative, potential supply rather than numbers of larvae, settlement or recruitment, but they can enter an SDM alongside environmental variables. Connectivity contributes to the replenishment of local populations and their recovery after disturbance (Cowen et al. 2006, Botsford et al. 2009, Watson et al. 2011), and connectivity metrics have been used to identify source and sink areas and to inform marine conservation planning (Muenzel et al. 2023). Their contribution to explaining species distributions, however, has rarely been tested (but see Cecino et al. 2021).

Larval dispersal in the Limfjorden has been modelled before. For blue mussels (*Mytilus edulis*), biophysical modelling and population genetics indicated a well-connected system (Pastor et al. 2021), and a sensitivity analysis showed how dispersal responds to environmental and biological change (Pastor et al. 2023). For cockles, Hansen et al. (2024) found that commercially productive beds depend largely on larval import from less exploited spawning beds elsewhere, whereas other areas are comparatively isolated and rely mostly on self-recruitment. Some areas predicted to receive substantial larval supply supported no cockles, which suggests that environmental conditions may limit establishment independently of larval availability. Whether environmental conditions explain that mismatch has not been tested.

Here we combine survey data for cockles in the Limfjorden (8,378 stations, 2018–2025) with environmental predictors from a coupled hydrodynamic and biogeochemical model, fishing intensity, and connectivity metrics from a biophysical dispersal model. We model occurrence and biomass separately, because whether a bed establishes and how much biomass it accumulates may depend on different processes. If larval supply limits distribution, cockles should occur more often, and occupied beds should hold more biomass, where predicted supply is higher, once habitat is accounted for. We test this by asking whether predicted larval supply explains variation in occurrence and biomass beyond environmental conditions and residual spatial structure.

## 2. MATERIALS AND METHODS

### 2.1. Study area and cockles

The Limfjorden is a shallow estuarine system that crosses the Jutland Peninsula in northern Denmark, connecting the North Sea in the west with the Kattegat in the east (Fig. 1). It consists of a series of shallow basins linked by narrow straits and channels, so water exchange and circulation vary strongly across the system (Hofmeister et al. 2009). Mean depth is about 4.5 m and the tidal range only about 0.1–0.2 m (Wiles et al. 2006, Dolmer & Frandsen 2002). Nutrient loading from an agricultural catchment makes the Limfjorden eutrophic, and oxygen depletion occurs regularly in summer, with an extent that varies among basins (Schourup-Kristensen et al. 2023).

**Figure 1.**
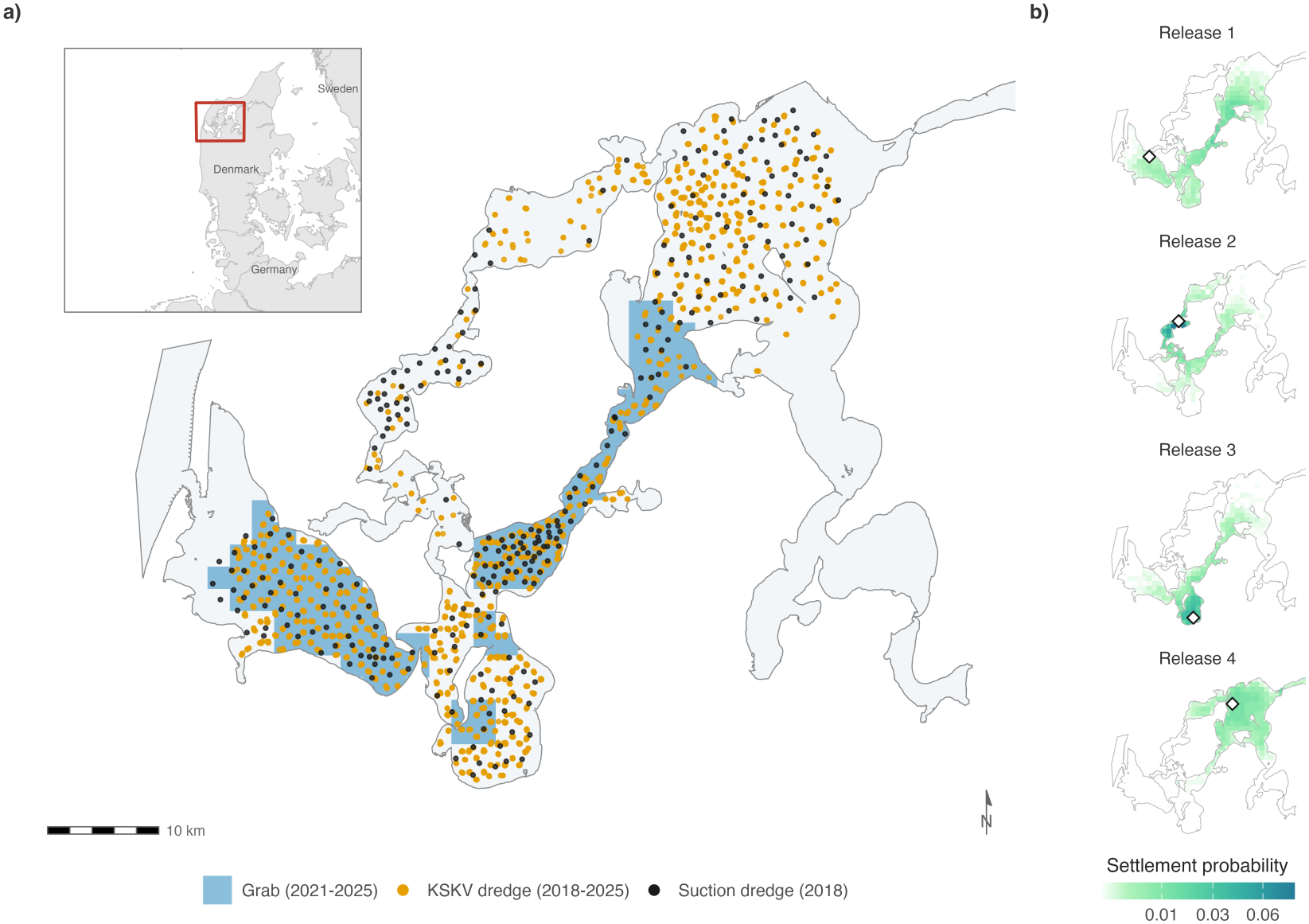
Study area, survey data and predicted larval connectivity. (a) Cockle survey data in the Limfjorden, Denmark. Inset: location of the Limfjorden. (b) Larval settlement footprints for four example release cells (white diamonds), selected from cells where cockles were recorded. Colours give the simulated probability that a larva released in that cell settles in each grid cell.

Until recently, populations of blue mussels (*Mytilus edulis*), European flat oysters (*Ostrea edulis*) and cockles (*Cerastoderma* spp.) supported important commercial fisheries in the Limfjorden (e.g. Nielsen & Petersen 2019, Nielsen et al. 2021, Freitas et al. 2024a). In 2017–2023, the cockle fishery accounted for 40% of Danish bivalve landings by value (Fiskeristyrelsen 2026) and 58% of European cockle landings by weight (Eurostat 2026), making it the most valuable bivalve fishery in Denmark and the largest cockle fishery in Europe.

The common cockle *Cerastoderma edule* and the lagoon cockle *C. glaucum* are infaunal bivalves that live just below the sediment surface in sandy to muddy habitats, along the coasts of the northeastern Atlantic and adjacent seas from Iceland and Norway to Senegal and the Black Sea (Dabouineau & Ponsero 2011, Malham et al. 2012). Both species occur in the Limfjorden, often in sympatric populations (Brock 1980, Ivell 1981, Freitas et al. 2024a). They can be distinguished morphologically (Parada 2018), but the surveys did not separate them, so we analysed them together as *Cerastoderma* spp.

### 2.2. Cockle surveys

We combined cockle data from three surveys that differ in gear, sampled area and spatial coverage (Fig. 1a). The 2018 cockle stock survey covered the fjord on a sparse grid of stations (*n* = 283; Supplementary Fig. S1) with a hydraulic suction dredge 0.75 m wide, towed over 44–392 m (swept area 33–294 m^2^, median 115 m^2^) (Freitas et al. 2023). The 2021–2025 cockle stock surveys sampled selected beds and fishing areas at high resolution with a 0.1 m^2^ Day grab, which digs about 15 cm into the sediment (*n* = 5,305; Freitas et al. 2024a). These surveys therefore covered limited parts of the fjord that varied among years. We also added cockle catches from the 2018–2025 blue mussel and oyster surveys (Konsekvensvurdering, KSKV; Nielsen & Petersen 2019), which used an oyster dredge 0.965 m wide towed over roughly 100 or 400 m (dredged area 81–670 m^2^, median 375 m^2^). We retained only KSKV stations within 4 km of a cockle survey station, so that the spatial domain remained that of the cockle surveys (*n* = 2,790). In total, the data comprised 8,378 stations, of which 1,537 (18.3%) held cockles.

The three surveys differ in what they record and where they sampled. The grab samples a small, fixed area with complete sampling efficiency, giving reliable estimates of biomass. A single cockle in a grab corresponds to 10 individuals m*^−^*^2^, so the grab registers cockles only where they occur at least at that density. The suction dredge also samples with full efficiency, but over an area roughly a thousand times larger, so each sample averages cockle density along the whole tow, across both empty and dense patches. The surveys also differed in design. The grab surveys focused on areas known to hold cockles, while the suction-dredge survey covered a larger part of the Limfjorden, including many areas without cockle populations. Because of differences in both gear and design, positive samples from the two surveys represent different parts of the density distribution, with a median positive biomass of 3.9 g m*^−^*^2^ in the suction-dredge survey and 2,630 g m*^−^*^2^ in the grab surveys. We therefore chose not to model them jointly. Finally, the oyster dredge catches cockles with variable and unknown efficiency, so its records confirm presence but cannot reliably establish absence or quantify biomass (Freitas et al. 2024a). We therefore used all three surveys to model occurrence, with a survey-specific effect to absorb differences in detectability, and only the grab surveys to model biomass where cockles were present (Section 2.7).

### 2.3. Environmental and fishing predictors

We described habitat with depth, bottom temperature, bottom salinity, the number of days per year with bottom dissolved oxygen below 4 mg l*^−^*^1^ (hereafter low-oxygen days), the maximum bottom shear stress from waves and currents, and sediment type (Fig. 2a–f; Table 1). We also included dredge fishing intensity (Fig. 2g). Sediment type entered the models as a factor and all other predictors as continuous variables.

**Figure 2.**
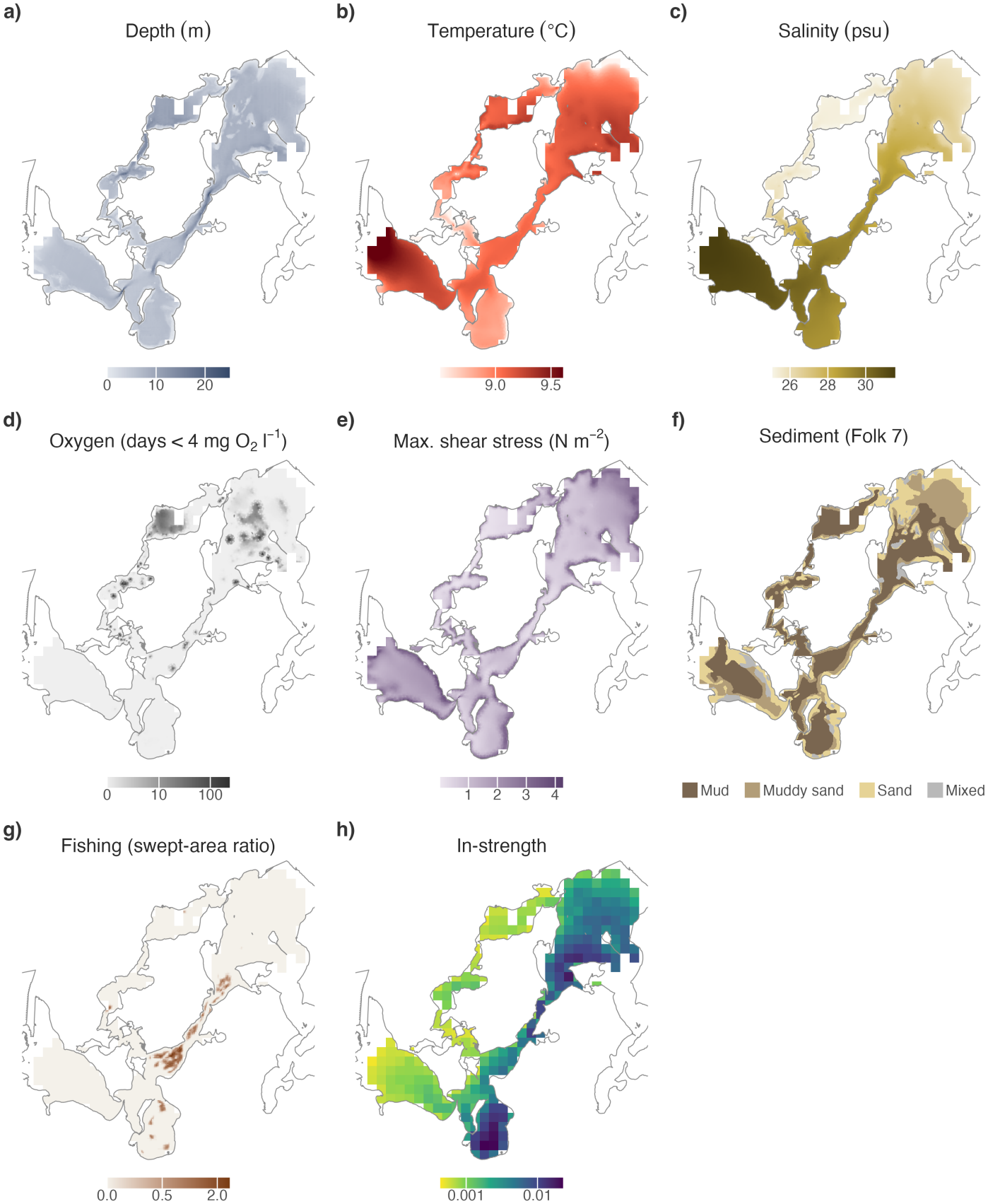
Model predictors: (a) depth, (b) bottom temperature, (c) bottom salinity, (d) oxygen (days per year with bottom dissolved oxygen below 4 mg l*^−^*^1^), (e) maximum bottom shear stress, (f) sediment type (Folk classes), (g) fishing intensity and (h) presence-weighted in-strength, the connectivity metric used in the models. Fishing intensity is shown as the mean swept-area ratio over the 2016–17 to 2024–25 fishing seasons; the models instead used the swept-area ratio of the season preceding each survey.

**Table 1:**
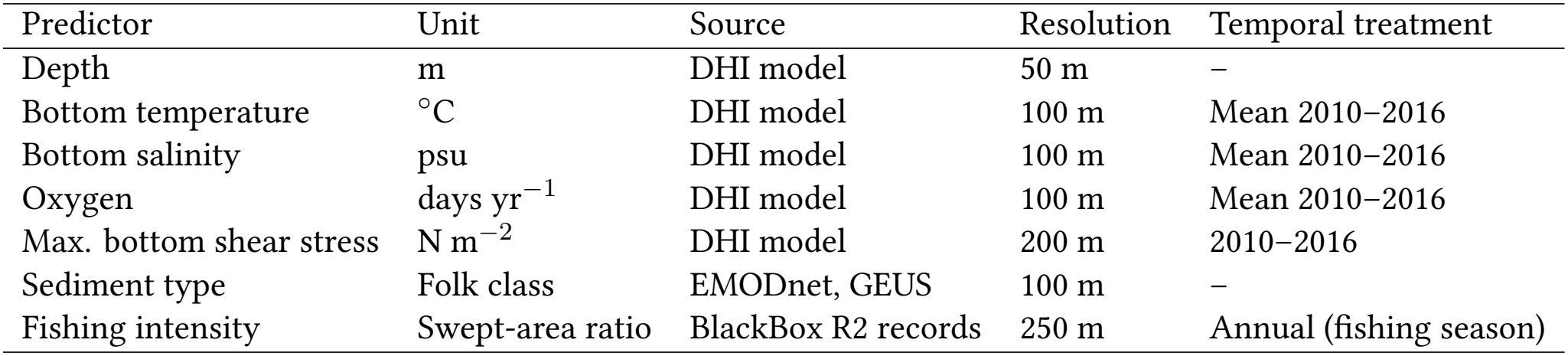
Predictors of cockle occurrence and biomass, extracted at the position of each station from their native rasters. DHI model: coupled hydrodynamic and biogeochemical model of the Limfjorden (DHI 2019a). Oxygen: days per year with bottom dissolved oxygen below 4 mg l*^−^*^1^. Sediment type was rasterised from a 1:250,000 map, so its effective resolution is much coarser than 100 m.

| Predictor | Unit | Source | Resolution | Temporal treatment |
|---|---|---|---|---|
| Depth | m | DHI model | 50 m | – |
| Bottom temperature | °C | DHI model | 100 m | Mean 2010–2016 |
| Bottom salinity | psu | DHI model | 100 m | Mean 2010–2016 |
| Oxygen | days yr<sup>−1</sup> | DHI model | 100 m | Mean 2010–2016 |
| Max. bottom shear stress | N m<sup>−2</sup> | DHI model | 200 m | 2010–2016 |
| Sediment type | Folk class | EMODnet, GEUS | 100 m | – |
| Fishing intensity | Swept-area ratio | BlackBox R2 records | 250 m | Annual (fishing season) |

Temperature, salinity and low-oxygen days can constrain cockle survival and performance. Temperature and oxygen depletion have both been associated with cockle mortality (Burdon et al. 2014), and salinity determines the distribution of the two *Cerastoderma* species across the Baltic and adjacent seas (Brock 1980). Depth and shear stress represent the bathymetric and hydrodynamic conditions of the seabed, and sediment type describes the substrate that cockles burrow into (Malham et al. 2012). We included fishing intensity because dredges remove cockles, whether targeted or as bycatch, and disturb the surface sediment, so fishing can depress biomass at a site independently of habitat conditions.

Depth, temperature, salinity, oxygen and shear stress came from a coupled hydrodynamic and biogeochemical model of the Limfjorden including a spectral wave model, calibrated and validated over 2000–2016 (DHI 2019a). Except for depth, each was averaged over 2010–2016 and treated as temporally static. This period precedes the surveys (2018–2025), so the averages describe long-term conditions at each site rather than conditions during each of the years sampled. We assume that long-term conditions constrain the persistence of cockle beds more strongly than interannual variation does. The model generally overestimates bottom oxygen concentrations in the Limfjorden and therefore underestimates the occurrence and frequency of hypoxia (F. T. Hansen, T. Kuhlman & S. Barzegar unpubl. data). Provided this bias is similar across the fjord, low-oxygen days still rank sites correctly by how often oxygen is depleted, but understate how often depletion occurs. Sediment type came from the EMODnet Geology 1:250,000 seabed substrate map (EMODnet Geology 2026), which in the Limfjorden is compiled by GEUS (GEUS 2026). We used the four Folk classes present in the sampled area: mud, muddy sand, sand and mixed sediment. Fishing intensity was the swept-area ratio, the area swept by fishing dredges divided by cell area, summed on a 250 m grid for each fishing season from 2016–17 to 2024–25, obtained from black-box records of fishing activity (BlackBox R2, Anchor Lab). Each station received the ratio for the season preceding its survey year, for instance 2020–21 for a survey in 2021. Unlike the environmental predictors, fishing intensity therefore varies among years. All predictors were extracted at the position of each station from their native rasters (Table 1).

### 2.4. Biophysical model

Larval dispersal was simulated with a coupled biophysical model combining the 3D hydrodynamic model MIKE 3 FM with an individual-based module (MIKE ECO Lab) that couples Lagrangian (individual-based) and Eulerian (concentration-based) formulations (DHI 2025). The same model was used to extract the environmental predictors for the study (Section 2.3).

The hydrodynamic domain covered the Limfjorden on an unstructured flexible mesh, with a horizontal resolution ranging from under 100 m in narrow straits and inlets to 500 m in open areas, and 20 vertical strata comprising five sigma layers in the upper 5 m and 15 z-layers each 1 m thick. The model was forced at the western and eastern open boundaries, connecting the Limfjorden to the North Sea and the Kattegat respectively, using water level, salinity and temperature from DHI’s operational North Sea model (UKNS2) (DHI 2019b). It was calibrated and validated against time series of salinity and temperature measured at 33 monitoring stations in the Limfjorden (Erichsen & Birkeland 2019).

The individual-based model of cockle larval dispersal is described in detail by Hansen et al. (2024). Briefly, simulated larvae were released at the seabed on a 1 km grid covering the model domain (1,539 release locations), with one agent per location every 6 h throughout the spawning period from 1 May to 30 June in each year from 2010 to 2016. Agents that became stranded on flooding and drying elements of the model mesh were excluded, so the number of agents analysed varied among years. Stranding occurred mainly in the narrow straits east of Løgstør Bredning, away from the western and central parts of the fjord where cockles occur, so the exclusion is unlikely to affect connectivity there substantially (Hansen et al. 2024). Constant horizontal (1 m^2^ s*^−^*^1^) and vertical (0.01 m^2^ s*^−^*^1^) dispersion coefficients accounted for hydrodynamics unresolved by the computational mesh. Simulated larvae were tracked for a pelagic larval duration of 35 days, within the range used in previous dispersal studies (e.g. Coscia et al. 2020). Simulated larval supply from four example release locations is shown in Fig. 1b.

### 2.5. Connectivity matrix

To quantify potential larval connectivity, we divided the Limfjorden into a regular 2 *×* 2 km grid and treated each cell as a site and network node. We intersected the start and end positions of simulated larvae from the seven release years (2010–2016) with this grid to identify the source and destination site of each larva. From these counts we built a connectivity matrix **C**, in which *C_ij_* is the probability that a larva released at site *i* ends at site *j* (Cowen & Sponaugle 2009). We calculated *C_ij_* as the number of larvae from site *i* that reached site *j*, divided by the total number released from site *i*, including larvae lost across the model boundaries. Each row of **C** therefore sums to the fraction of larvae retained in the fjord.

A site can export larvae only if cockles live there, so we weighted each source site by its predicted probability of cockle presence. The presence-weighted matrix **W** has elements *W_ij_* = *p_i_C_ij_*, where *p_i_* is the presence probability in source site *i*. We predicted *p_i_* from a Bernoulli model with a logit link, fitted to the survey presence–absence data with the same structure as the occurrence part of the SDMs (Section 2.7) but without environmental covariates. The model contained an intercept, survey and year as factors, and a spatial random field, and was fitted on the same barrier mesh as the SDMs. We predicted *p_i_* at the centre of every grid cell containing at least one survey station, for the grab survey in the most recent year (2025). Cells without survey stations received a weight of zero.

We deliberately excluded environmental covariates from this model. The SDMs already use them to explain cockle distribution, so including them here would carry the same environmental signal into the connectivity metric and could count it twice when connectivity and habitat are fitted together.

### 2.6. Network metrics

We treated the presence-weighted matrix (**W**) as a weighted, directed network in which nodes represent sites and edges represent larval exchange. We removed sites with a weighted row sum of zero, both as sources and as destinations. These were sites without survey stations and surveyed sites that released no simulated larvae. This left 261 sites in the network. Sites outside the network received a value of zero for every metric.

Our primary metric was in-strength (Fig. 2h), which measures the potential larval supply a site receives. We calculated it as the sum of the weights of all edges entering a site, divided by the total edge weight of the network (Squartini et al. 2013). Sites with high in-strength can act as important recruitment and settlement areas. Because edges were weighted by the predicted probability of cockle presence in the source site, in-strength reflects supply from sites likely to be occupied by cockles.

For robustness, we calculated four node-level metrics on **W**: in-degree, in-closeness, eigenvector centrality and transitivity (Supplementary Fig. S2). In-degree is the number of unique source sites connected to a destination site, including the site itself when larvae are retained locally (Freeman 1979), and therefore the diversity of larval sources reaching a site. In-closeness measures how readily other sites reach a site. We calculated it as the inverse of the average shortest-path distance from the sites that can reach it (Estrada & Bodin 2008). We converted edge weights to distances as *−* log *W_ij_*, so the shortest path is the most probable dispersal route. Eigenvector centrality, calculated on the weighted, directed network, measures how much a site receives larvae from sites that are themselves central (Bonacich 1987). Sites with high eigenvector centrality receive larvae from other highly connected sites that are likely occupied. Finally, transitivity measures local network cohesion. It is the probability that two neighbours of a site are themselves directly connected (Watts & Strogatz 1998), and it ranges from 0 to 1. We calculated it as the local clustering coefficient on the undirected, unweighted network. All metrics were calculated in R version 4.6.1 (R Core Team 2024) with the `igraph` package (Csardi & Nepusz 2006).

### 2.7. Species distribution models

We modelled cockle occurrence and biomass (g m*^−^*^2^) with a two-part (hurdle) spatial generalized linear mixed model (GLMM). Cockles were absent from most stations and biomass was strongly right-skewed where present, so the model combined a binomial model for occurrence with a generalized gamma model for biomass where present. Because the surveys differ in what they record (Section 2.2), the two parts were fitted to different data. Occurrence was modelled at all *n* = 8,378 stations of the three surveys, and biomass where present at the 1,220 grab stations with cockles. For an observation *y***_s_***_,t_* at location **s** in year *t*,

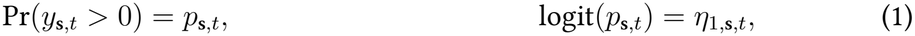

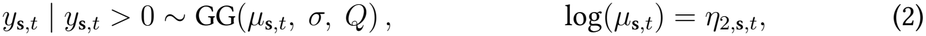

where *p***_s_***_,t_* is the probability of cockle occurrence and *µ***_s_***_,t_* the expected biomass where present. We did not use sampled area as an offset. Under a complementary log-log link, an offset of log(sampled area) assumes that the expected number of cockles in a sample increases in proportion to the area sampled, as it would if cockles were randomly scattered. Cockles are strongly aggregated, and this assumption did not hold. Within the suction-dredge survey, longer tows were not more likely to contain cockles, and models with area offsets fitted worse than a logit model without them (ΔAIC = +15.8). Biomass where present followed a generalized gamma distribution (GG; Prentice 1974, Dunic et al. 2025) with scale *σ* and shape *Q*, which includes the gamma and lognormal distributions as special cases. It fitted the grab biomass better than a gamma distribution (ΔAIC = *−*15), with residuals closer to uniform.

The two parts had their own linear predictors,

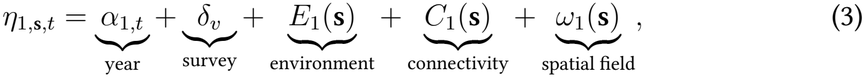

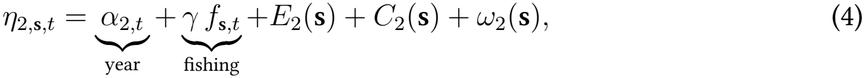

with

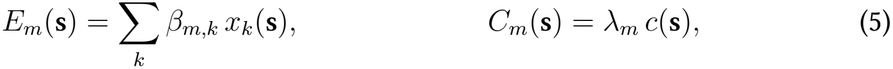

where *m* = 1, 2 denotes the occurrence and biomass parts.

Year entered both parts as a categorical intercept *α_m,t_*, accounting for interannual differences in occurrence and biomass. Survey entered the occurrence part only, as an effect *δ_v_* of the survey *v* that sampled the station, with the grab survey as reference (*δ*_grab_ = 0). It absorbs differences among gears in sampled area and catch efficiency, and was not needed in the biomass part, which was fitted to grab data alone. Fishing intensity *f***_s_***_,t_* was log(1 + swept-area ratio) in the fishing season preceding the survey, with effect *γ*. It entered the biomass part only, as a control for depletion of fished beds, because in the occurrence part it would mainly reflect fishers targeting existing beds. We treated survey, year and fishing as controls, included in every model, and reserved the term environment for the habitat predictors.

The environment block *E_m_* combines the environmental predictors *x_k_* with coefficients *β_m,k_*. Both parts included depth as a quadratic, bottom temperature, bottom salinity, oxygen and shear stress (Fig. 2a–e). Sediment type (Fig. 2f; mud as reference) entered the occurrence part only, because only one grab station with cockles lay on sand. The connectivity block *C_m_* is the effect *λ_m_* of the connectivity metric *c* of the 2 *×* 2 km grid cell containing the station (Fig. 2h). The spatial field *ω_m_*(**s**) is a Gaussian random field with Matérn covariance, a range parameter and marginal standard deviation *σ_ω,m_*, fitted on the barrier mesh described below (Section 2.7.1). The two parts share no parameters, so we fitted them separately. This is equivalent to a delta model in which the suction-dredge and KSKV stations contribute to the occurrence part only. Continuous predictors were standardised to zero mean and unit variance across all stations before fitting. Pairwise Spearman correlations among all continuous predictors, including the connectivity metrics, are shown in Supplementary Fig. S3, and correlations among the continuous predictors within any one model were below *|ρ|* = 0.7 in the four main models (maximum 0.53), but reached 0.72 and 0.76 in the sensitivity models with in-degree and in-closeness. We predicted expected cockle biomass per grab sample as the product of the predicted probability of occurrence and the predicted biomass where present. We propagated prediction uncertainty by drawing 500 times from the multivariate normal distribution of the parameter estimates of each part and calculating expected biomass for each draw (Supplementary Fig. S4).

#### 2.7.1. Spatial mesh

Survey effort was uneven. A few cockle beds were sampled densely by grab in most years, while the 2018 suction-dredge and KSKV surveys covered the rest of the fjord more sparsely. We therefore built a non-uniform mesh, with smaller triangles where sampling was dense and larger triangles where it was sparse. This keeps the stochastic partial differential equation (SPDE) approximation accurate where the data can resolve fine-scale variation, without wasting vertices elsewhere (Lindgren 2018). Because the Limfjorden has a complex, branching coastline, we used a barrier model (Bakka et al. 2019), setting the correlation range in mesh triangles over land to 10% of the range in water. Spatial correlation therefore follows the water and decays rapidly across land (Supplementary Fig. S5).

#### 2.7.2. Model comparison

To quantify how much environment and connectivity explain beyond the controls and residual spatial structure, we compared four model structures (Table 2). All structures included the controls and the spatial field (*ω*), and they differed only in whether the environment (*E*) and connectivity (*C*) blocks were included.

**Table 2:** Model structures compared. All structures also include the year intercepts (*α*) in both parts, survey effects (*δ*) in the occurrence part and fishing intensity (*γf* ) in the biomass part.

| Structure | Blocks in the linear predictor |
|---|---|
| Space | *ω* |
| Space + Environment | *E* + *ω* |
| Space + Connectivity | *C* + *ω* |
| Space + Environment + Connectivity | *E* + *C* + *ω* |

We first compared the models with Akaike’s Information Criterion (AIC; Akaike 1974), which measures relative in-sample support while penalising model complexity. We compared models for occurrence, for biomass where present, and for both together, using the total AIC (the sum of the two parts, since they share no parameters).

To assess whether environmental conditions and connectivity improved predictions at locations not used for fitting, we also compared the four structures using spatially blocked 10-fold cross-validation (Roberts et al. 2017). The blocks were the 2 *×* 2 km grid cells of the connectivity model, so all stations within a cell were held out together. Cells were randomly assigned to ten folds and the two parts were cross-validated separately (Supplementary Fig. S6). Each model was fitted ten times, each time omitting one fold, and predictions were made for the held-out observations. We incorporated prediction uncertainty by drawing 500 times from the multivariate normal distribution defined by the maximum-likelihood estimates and their covariance matrix. Models were compared using the expected log predictive density (ELPD) of the held-out observations (Vehtari et al. 2017). The total ELPD of each station was the sum of its occurrence term and, for grab stations with cockles, its biomass term. For each predictor block (environment or connectivity), we calculated the difference in ELPD between models with and without that block, and its standard error across observations. Positive differences indicate better out-of-sample prediction.

As a sensitivity analysis, we refitted the full model (Space + Environment + Connectivity) with each of the four alternative connectivity metrics in place of in-strength, keeping the rest of the specification unchanged, and compared the resulting models using AIC.

To check whether larval access limits where cockles occur, we classified the sampled 2 *×* 2 km cells as occupied, suitable but empty, or unsuitable and empty. Occupancy was predicted by the occurrence part of the Space + Environment model, and environmental suitability by the same model refitted without the spatial field, both for a grab sample in 2025 at the centre of each cell. We converted each prediction to classes at the cutoff that maximised the true skill statistic against observed cell occupancy, and compared presence-weighted in-strength among the three classes. Connectivity was left out of both models, so that the classes did not depend on the supply being compared.

#### 2.7.3. Software

We fitted the spatial models with the R package `sdmTMB` (Anderson et al. 2025), development version 1.1.0.9024. `sdmTMB` uses the R package `TMB` (Kristensen et al. 2016) for automatic differentiation and the Laplace approximation, and the R package `fmesher` (Lindgren 2025) to build the sparse matrices of the SPDE-based Gaussian Markov random fields. Parameters were estimated by maximum marginal likelihood. We checked that the optimisation was consistent with convergence by confirming that the Hessian matrix was positive definite and that the maximum absolute gradient of the log-likelihood with respect to the fixed effects was below 0.001 (Anderson et al. 2025). We assessed model fit with simulation-based residuals for each part. We simulated 500 values at each station from each fitted part, drawing parameters from the multivariate normal distribution of the maximum-likelihood estimates, and computed each observation’s quantile among its simulations with the R package `DHARMa` (Hartig 2022). We checked these residuals for uniformity with Q–Q plots and mapped them in space (Supplementary Fig. S7). ELPD was calculated with the R package `loo` (Vehtari et al. 2017). All analyses were done in R version 4.6.1 (R Core Team 2024).

## 3. RESULTS

### 3.1. Cockles occur in a few dense beds, although larvae reach the whole fjord

Cockles were present at 1,537 of 8,378 stations (18.3%; 23% of grab and suction-dredge stations, 9% of KSKV stations), and biomass was concentrated in a few dense beds along the central channel and in the western and southern basins (Supplementary Fig. S4). This patchiness was not matched by larval supply: simulated larvae dispersed widely from every release site (Fig. 1b), and all but four stations received some larval input (presence-weighted in-strength *>* 0). Larvae therefore reached areas both with and without established beds.

### 3.2. Habitat determines where cockles occur

Occurrence was strongly structured by the environment (Table 3). Adding the environmental predictors to the spatial field lowered the AIC of occurrence by 70.8 and improved prediction of occurrence in held-out grid cells (ΔELPD = 90.6, SE 13.1). The probability of occurrence was highest at intermediate depths, peaking at 7.0 m (95% CI 5.7–7.9 m), increased with salinity (0.76 per SD on the logit scale; 95% CI 0.37 to 1.16) and declined with temperature (*−*0.48; *−*0.86 to *−*0.10) and maximum shear stress (*−*0.54; *−*0.87 to *−*0.21) (Fig. 3). It was lower on muddy sand than on mud (*−*0.98; *−*1.44 to *−*0.53), whereas sand and mixed sediment did not differ clearly from mud. Lastly, low-oxygen days had no clear effect on occurrence (*−*0.34; *−*0.75 to 0.07). Residual spatial autocorrelation decayed over a Matérn range of 2.3 km (95% CI 1.8–2.9 km), indicating that the remaining structure after accounting for the environment was fine-scale relative to the extent of the fjord.

**Figure 3.**
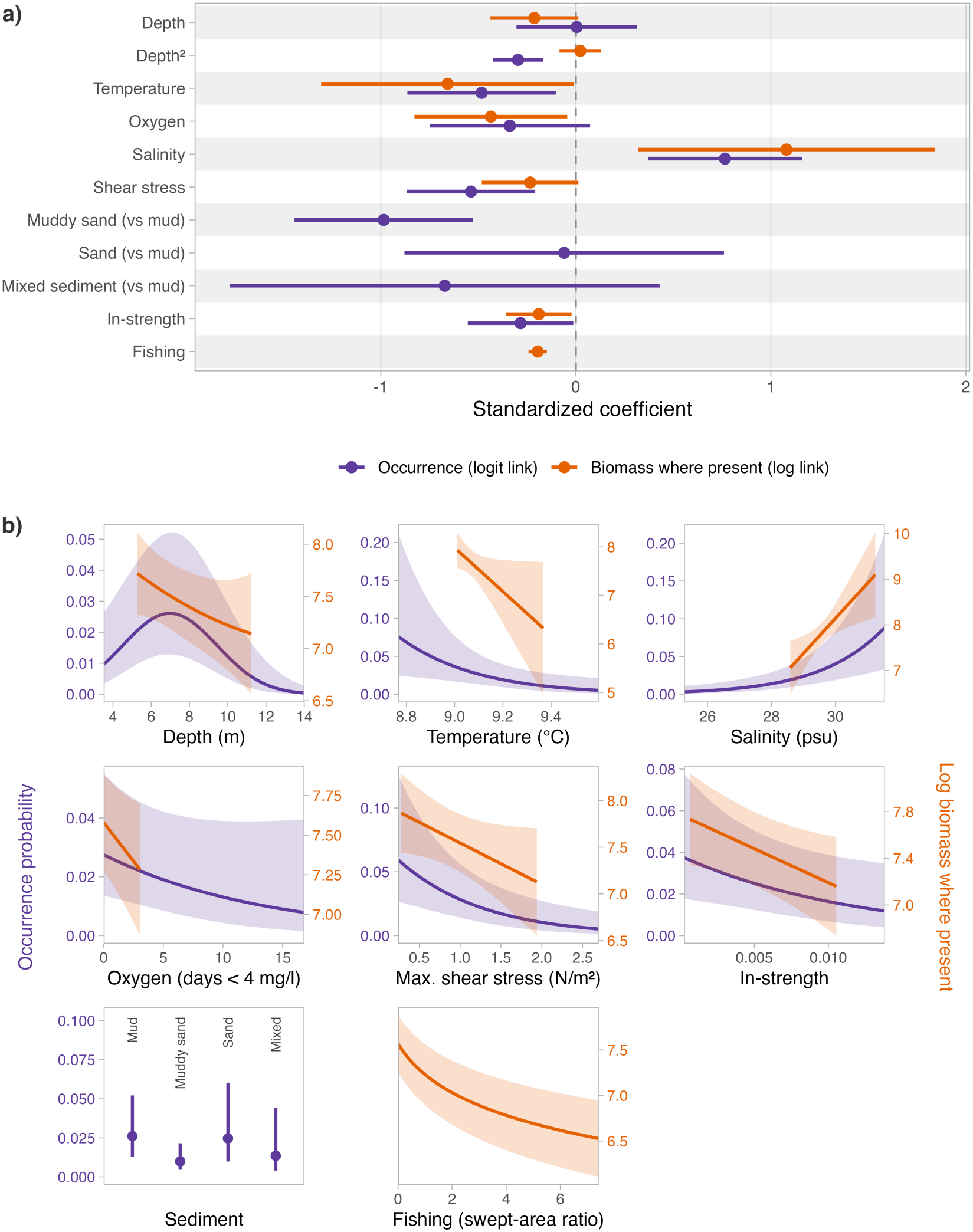
Full Space + Environment + Connectivity model. (a) Standardised coefficients (95% CI) for the occurrence part (binomial, logit link) and the biomass part (generalized gamma, log link); intercepts, survey and year effects not shown. (b) Partial effects on occurrence probability (purple, left axis) and log biomass where present (orange, right axis), other predictors at their mean, sediment at mud, spatial field at zero, grab survey in 2021.

**Table 3:** Model comparison for occurrence, biomass where present and the two parts combined. ΔAIC: difference to the lowest AIC. ΔELPD: difference in expected log predictive density to the best model in spatially blocked 10-fold cross-validation (SE in parentheses). Best values in bold. Connectivity is presence-weighted in-strength.

|  | ΔAIC |  |  | ΔELPD (SE) |  |  |
| Model | Occurrence | Biomass | Total | Occurrence | Biomass | Total |
|---|---|---|---|---|---|---|
| Space + Environment + Connectivity | **0.0** | **0.0** | **0.0** | **0.0** | -8.6 (7.3) | **0.0** |
| Space + Environment | 2.3 | 3.0 | 5.3 | -18.9 (5.2) | -16.7 (11.0) | -27.1 (8.6) |
| Space + Connectivity | 74.0 | 3.8 | 77.8 | -103.5 (13.3) | **0.0** | -95.0 (14.9) |
| Space | 73.1 | 10.7 | 83.8 | -109.5 (13.4) | -10.8 (8.1) | -111.7 (15.8) |

### 3.3. Larval supply improves predictions of occurrence modestly, in the opposite direction to a larval subsidy

Adding in-strength to the model containing environment and space lowered the AIC of occurrence by only 2.3, but improved prediction in held-out cells (ΔELPD = 18.9, SE 5.2; Table 3). Without the environmental predictors, in-strength did not improve prediction (ΔELPD = 5.9, SE 3.4), so it carries predictive information only in combination with habitat covariates.

The direction of the effect was opposite to a larval-subsidy expectation: the probability of occurrence decreased with in-strength (*−*0.28, 95% CI *−*0.55 to *−*0.01; Fig. 3). In-strength was highest in deeper (*ρ* = 0.51), less saline (*ρ* = *−*0.53) and more frequently hypoxic (*ρ* = 0.37) areas, although also where shear stress was low (*ρ* = *−*0.51; Supplementary Fig. S3). Hence, larvae tended to accumulate in areas that our environmental model identifies as relatively poor cockle habitat.

Larval access did not explain why suitable habitat was unoccupied. All sampled sites received larvae from other sites, and the 51 sites predicted to be environmentally suitable but unoccupied received similar supply to occupied sites, with 98% above the 10th percentile of supply among occupied sites (Supplementary Fig. S8).

Results were similar across connectivity metrics. In-strength, chosen *a priori*, also gave the lowest AIC for occurrence (ΔAIC +3.0 to +4.3 for the four alternatives; Supplementary Table S1), and no alternative metric had an occurrence coefficient whose confidence interval excluded zero (Supplementary Fig. S9).

### 3.4. Biomass among beds varies with year, recent fishing and oxygen

Among grab stations with cockles present, the full model (Space + Environment + Connectivity) had the lowest AIC for biomass (ΔAIC +3.0 to +10.7 for the other structures; Table 3). Biomass varied between years, from about half (2023) to about twice (2024) that in 2021, and was lower in beds fished in the preceding season (*−*0.20 per SD of log(1 + swept-area ratio); 95% CI *−*0.24 to *−*0.15); 44% of the grab stations with cockles had been fished in the preceding season. Biomass also declined with low-oxygen days (*−*0.44; *−*0.83 to *−*0.04) and temperature (*−*0.66; *−*1.31 to *−*0.01) and increased with salinity (1.08; 0.32 to 1.84), while its relationships with shear stress (*−*0.23; *−*0.48 to 0.01) and depth were not clearly different from zero. Biomass was weakly lower where in-strength was high (*−*0.19; *−*0.36 to *−*0.02). The remaining spatial structure was weak, with a Matérn range of 1.5 km (95% CI 0.8–3.0 km) and a standard deviation of 0.40 on the log scale.

In cross-validation, however, neither predictor block clearly improved prediction of biomass in held-out cells. Notably, adding the environment did not improve it (ΔELPD = *−*5.9, SE 6.9, relative to Space), and adding in-strength improved it only within its standard error (10.8, SE 8.1, relative to Space; 8.2, SE 6.4, relative to Space + Environment). Among the alternative connectivity metrics, eigenvector centrality (*−*0.30; *−*0.55 to *−*0.04) and in-closeness (*−*0.34; *−*0.68 to *−*0.001) were also negatively related to biomass, whereas transitivity was positively related (0.43; 0.05 to 0.81), and all were within 3.2 AIC units of in-strength (Supplementary Table S1; Supplementary Fig. S9).

Combining the two parts, the full model had the lowest total AIC (ΔAIC = 5.3 for Space + Environment) and the best total predictive performance (in-strength added to Space + Environment: ΔELPD = 27.1, SE 8.6; Table 3).

## 4. DISCUSSION

Simulated larvae reached nearly every one of the 8,378 surveyed stations in the Limfjorden, yet cockles occurred at fewer than one in five stations. Occupancy was strongly related to the physical environment, whereas adding modelled connectivity to a model already containing environmental predictors and spatial structure improved prediction only modestly, and in the opposite direction to that expected from a larval subsidy: cockles were less likely to occur where predicted supply was highest. Among occupied beds, biomass varied between years and was lower where recent fishing was more intensive and low-oxygen days more frequent, while the remaining fine-scale spatial structure was weak. Together, these results suggest that, at the spatial and temporal scales resolved here, larval supply does not constrain the distribution of cockles across the Limfjorden. Instead, the principal spatial filter appears to occur after larvae have the opportunity to arrive, through the environmental conditions experienced at any given site.

### 4.1. Larval supply, settlement and survival

This interpretation rests on a distinction between larval supply, settlement and post-settlement survival, and we simulated only the first. That simulated larvae reach a site shows that larvae could arrive there, not that they settled or survived. Larval behaviour and small-scale hydrodynamics can decouple dispersal from settlement (Pineda et al. 2010), and in many benthic invertebrates more than 90% of juveniles die after settlement, often over small spatial scales (Gosselin & Qian 1997, Hunt & Scheibling 1997). In juvenile cockles, these losses show no detectable density dependence and are dominated instead by biological and environmental processes (Andresen et al. 2014). Where conditions are poor, they can outweigh supply. In *Ostrea lurida*, inner-estuarine sites received abundant larvae but produced few recruits, because low salinity killed juveniles after settlement, whereas outer sites were supply-limited (Pritchard et al. 2016). In cockles, mortality is high in the first months after settlement and continues through winter, falling to near zero only once juveniles reach 10–12 mm (Guillou & Tartu 1994), whereas our surveys record cockles only from about 9–12 months of age (Freitas et al. 2023). Observed occurrence therefore records only the cockles that survived most of their first year, and spat that settled and died before then go unrecorded. We cannot tell whether larvae failed to settle in unsuitable parts of the fjord or settled and then died, but either would produce what we observed: widespread supply with restricted occurrence.

### 4.2. Connectivity as a permissive rather than limiting factor

A weak contribution is not evidence that dispersal is ecologically unimportant. It means that variation in larval supply explains little of the variation in occurrence and biomass that habitat and spatial structure leave unexplained. For instance, Cecino et al. (2021) reported a similar result for the distribution of a sea urchin and a snapper, where network centrality metrics did not reduce predictive performance but contributed far less than the environmental variables. Connectivity may be permissive rather than limiting. Larvae need to reach suitable habitat, but once dispersal is sufficiently widespread, further variation in supply contributes little to explaining where adults occur or how much biomass they reach. In the Limfjorden, larval supply is likely to be saturated in this sense. Cockles are highly fecund (Malham et al. 2012), and dense beds release their larvae into a shallow system holding a small volume of water (mean depth about 4.5 m), so larval concentrations during the spawning season should be high. Larvae may therefore exceed the numbers needed for successful recruitment almost everywhere. Our connectivity metric describes relative rather than absolute supply, so we could not test this directly.

Whether connectivity limits distribution could therefore vary among systems. Isolated or weakly connected systems can remain strongly structured by dispersal limitation (Heino et al. 2015), whereas where dispersal is pervasive, little spatial variation in supply remains for connectivity to explain. Connectivity can also act in another way, by determining whether a population reaches suitable habitat it does not yet occupy. Assis et al. (2026) projected future ranges of marine forest species from environmental suitability and then removed the suitable areas that modelled larvae could not reach, which substantially reduced projected expansion. Connectivity there constrained access to new habitat rather than competing with habitat inside the occupied range. The Limfjorden sits nearer the pervasive end of this spectrum. Suitable sites without cockles received as much larval supply as occupied sites, so lack of access does not explain why they were empty. The assumption that larvae reach suitable habitat holds here, but it should be tested in systems where dispersal is more restricted (Barve et al. 2011).

### 4.3. Decoupling of larval supply and habitat

Connectivity was not only weak as a predictor. After accounting for habitat, it was negatively associated with both occurrence and biomass, and its relationship with habitat explains why. In-strength was highest where water was deeper, less saline and more often oxygen depleted (*ρ* = 0.51, *−*0.53 and 0.37, respectively), and also highest where shear stress was low. The first three describe the least suitable areas in our habitat model. Potential larval supply and habitat suitability are therefore spatially decoupled here. Such decoupling follows when the physical processes that transport and concentrate larvae differ from those governing post-settlement survival (e.g. White & Caselle 2008). Hansen et al. (2024) anticipated it in this system, finding high predicted supply in areas without cockles and arguing that environmental conditions constrain establishment more than larval availability.

Connectivity is inherently directional, and our analysis captured only its receiving side. High connectivity does not necessarily imply reciprocal exchange. The Limfjorden is open at both ends and carries a net flow from the North Sea towards the Kattegat. Simulated larvae therefore moved mainly eastward, most connected sites exchanged larvae in one direction only, and larvae released near the eastern opening were often carried out of the fjord. Our metrics counted larvae arriving at a site, so we tested whether receiving larvae limits occupancy. Export is a separate question, because the larvae a site exports benefit the sites downstream rather than the cockles living there, and leave no trace in a model of local occurrence or biomass. In the same system, Hansen et al. (2024) found that the most productive commercial beds depend mainly on larvae imported from less exploited areas. Those source areas, rather than spatial variation in supply, are where connectivity is most likely to matter for management.

### 4.4. Biomass of established beds

Among occupied beds, biomass responded to filters that act once a bed is established. Modelled from the grab survey alone, biomass varied between years and with fishing intensity, and the residual spatial field was weak (range 1.5 km, standard deviation 0.40 on the log scale). That range matches the patchiness reported for cockles on intertidal flats (Kraan et al. 2009), which suggests that similar processes structure beds in the subtidal Limfjorden. Biomass fell by about 18% per standard deviation of recent fishing intensity. Fishers target dense beds, which would bias this estimate upward, so targeting cannot explain the negative effect. Fishing is, however, also directed by cockle size and meat content, and surveys probably take place after beds have passed their peak biomass. Since 2023, growth has not compensated for high natural mortality, possibly because of food depletion, and bed biomass has declined from one year of age onwards (Freitas et al. 2024b, Freitas & Petersen 2025, Freitas et al. 2026). Fished beds may therefore have been declining regardless of fishing, and part of the association could reflect this natural decline rather than an effect of fishing. Our analysis also does not account for whether a bed was surveyed before or after it was fished in a given season, or for beds first found in a survey and fished only afterwards, so the estimated effect combines biomass recorded both before and after fishing. Dredging also modifies sediment and can reduce settlement, though the magnitude of such effects remains debated (Piersma et al. 2001, van der Meer & Folmer 2023). In the Limfjorden it does not prevent recruitment. Settlement and adult beds recur in regularly fished areas, sometimes at the same locations (e.g. Salling Sund, Kås Bredning), and the most intensively fished basin held the highest cockle abundance in 2013–2023 (Freitas et al. 2023).

Standing biomass also integrates demographic history rather than current conditions. It reflects the recruitment and survival of successive cohorts, so a bed sampled today carries the imprint of earlier years. Magalhães et al. (2016) found that recruitment timing set cohort density, lifespan and production in an unexploited cockle population, while adult spawner biomass did not predict later recruitment. Density dependence compounds this. Adult cockles reduce settlement and post-settlement survival through larviphagy and competition for food (Malham et al. 2012), one-year-old cockles in the Limfjorden are smaller at higher densities (Freitas et al. 2024a), and slow juvenile growth is linked to lower cohort survival on intertidal flats (de Montaudouin et al. 2021). In the Danish Wadden Sea, a single cohort of some 60,000 spat m*^−^*^2^ suppressed later recruitment before the population disappeared (Jensen 1992). Where a few strong year classes dominate the standing stock, present-day habitat may explain little of the variation in biomass.

### 4.5. Habitat relationships

The habitat relationships describe where cockle beds sit along the environmental gradients of the Limfjorden rather than direct physiological responses. Salinity at the survey stations ranged only from about 25 to 32 psu, well above the levels at which newly settled juveniles suffer high mortality (about 15 psu; Peteiro et al. 2018) and far from the gradient separating *Cerastoderma* species in the Baltic (Brock 1980). Salinity and temperature co-varied along the fjord, and the temperature coefficients changed markedly when salinity was dropped, while the remaining effects did not. We therefore read the two together as the gradient in water masses between the North Sea and Kattegat ends of the fjord, which also carries differences in water exchange, stratification and stagnation (Schourup-Kristensen et al. 2023), and probably in sediment geochemistry, which can affect settlement and post-settlement survival. Depth and shear stress likewise describe the physical setting of the beds rather than a single mechanism. Occurrence peaked at intermediate depths and declined with shear stress, as in other estuaries where cockle occurrence showed an optimum along current velocity (Ysebaert et al. 2002) and was largely described by current velocity and emersion time (Kater et al. 2006). Substrate matters too, with occurrence in the Schelde peaking in fine sand of 100–150 *µ*m median grain size (Ysebaert et al. 2002). In our data, however, occurrence was lower on muddy sand than on mud. The sediment map compiles surveys with different classification schemes at 1:250,000, and nearly all grab stations with cockles fell in areas mapped as mud, so this association reflects the mapped sediment at a coarse scale rather than the sediment of individual beds, and should not be strictly interpreted as a sediment preference. Oxygen is the one predictor whose effect fits a clear mechanism. Cockles tolerate concentrations well below our 4 mg l*^−^*^1^ threshold for days to weeks (Rosenberg et al. 1991), so persistent exposure should depress growth and condition without killing outright. That acts on the biomass of established beds more than on occurrence, which is what we found. Because the model underestimates hypoxia in the Limfjorden (Section 2.3), cockles probably experienced oxygen depletion more often than our predictor indicates, which strengthens the case for chronic exposure.

### 4.6. Limitations

The interpretation of these results is subject to three main limitations. First, sampling effort was uneven by design. A few beds were sampled intensively by grab while dredge surveys covered the rest of the fjord sparsely, and the gears differ in sampled area and efficiency. Standardised sampling across the fjord was unavailable for this period, so we used each survey for what it can record, taking all surveys for occurrence with survey-specific effects and the grab survey alone for biomass. The biomass relationships therefore apply to the grab-sampled beds. The survey effects also assume that detection differences between gears do not vary with conditions such as sediment, which we could not test, and residual differences in detectability could contribute to the residual spatial structure the model attributes to the field.

Second, the resolution of the connectivity estimates bounds the scale at which an effect can potentially be detected. Connectivity was calculated on 2 *×* 2 km cells, coarser than the residual spatial fields, so effects operating at finer scales would be averaged out. The estimates also inherit the resolution and assumptions of the hydrodynamic model, which can influence simulated dispersal as much as the biological parameterisation (Sciascia et al. 2022, Saint-Amand et al. 2023). Scale matters for a second reason. A spatially structured covariate and a spatial random field compete to explain the same variation, which can bias covariate estimates and reallocate variation between components (Hui et al. 2024, Mäkinen et al. 2022), to a degree set by the scales involved (Paciorek 2010). Our fitted fields had short ranges and absorbed mainly fine-scale residual variation. Connectivity, calculated on 2 *×* 2 km cells, varied smoothly across the fjord, as did temperature, salinity and oxygen, so confounding between these predictors and the field should be reduced rather than removed. Depth and shear stress, by contrast, change sharply over short distances along the coast, and shear stress is mainly wave-induced in shallow water, so their estimated effects are more exposed to competition with the field. The negative association between in-strength and habitat suitability is in any case inconsistent with the field having absorbed a positive connectivity effect. Our result is therefore evidence against a strong broad-scale connectivity signal at this resolution, not against connectivity effects in general.

Third, we summarised both connectivity and the environmental predictors as 2010–2016 means and entered survey years as factor effects. The analysis therefore concerns the spatial association between average larval supply and average habitat conditions over the survey period, not whether year-specific supply predicts subsequent recruitment. A time-varying connectivity model would test that directly, though the survey series is at present too short to be informative.

### 4.7. Implications for management

For management, our results suggest that improving habitat conditions may be more effective than targeting larval source areas when larval supply is already widespread. Simulated larvae reached virtually the entire survey domain, suggesting that increasing spawning biomass in specific source areas is unlikely, on its own, to expand the area available to cockles. Protecting established beds from physical disturbance and chronic deoxygenation acts more directly. Because transport is directional, however, protecting the areas that generate the supply may still be needed to maintain it. Part of this protection is already in place. Nissum Bredning, a Natura 2000 area at the western, upstream end of the Limfjorden, is currently not fished and holds a large contiguous cockle population, one of the donor areas that supply larvae to other parts of the fjord (Hansen et al. 2024, Freitas et al. 2024a). These conclusions hold only while supply remains widespread. Where supply limits a population, connectivity matters even more. McGeady et al. (2022) found that year-specific larval dispersal indices predicted adult density of Norway lobster (*Nephrops norvegicus*) on grounds with consistently low larval supply, but not on grounds where supply was consistently high. Connectivity-informed management is therefore most compelling where dispersal constrains population establishment. Widespread larval dispersal does not necessarily translate into widespread adult populations, and for cockles in the Limfjorden the conditions larvae meet on arrival matter more than spatial variation in predicted larval supply.

## ACKNOWLEDGEMENTS

We thank all the personnel involved in the data collection. During the preparation of this work the authors used Claude (Anthropic) to proofread the text, improve its readability and help draft the code used to produce figures. After using this tool, the authors reviewed and edited the content as needed and take full responsibility for the content of the published article.

## DATA AVAILABILITY

The cockle survey data and the fishing activity data from vessel black-box monitoring are not publicly available but aggregated data can be requested from Pedro S. Freitas (DTU Aqua). The larval connectivity matrices are available in the Supplement of Hansen et al. (2024).

## LITERATURE CITED

Akaike H (1974) A new look at the statistical model identification. IEEE Trans Automat Contr 19(6):716–723

Anderson SC, Ward EJ, English PA, Barnett LAK, Thorson JT (2025) sdmTMB: An R package for fast, flexible, and user-friendly generalized linear mixed effects models with spatial and spatiotemporal random fields. J Stat Softw 115:1–46

Andresen H, Strasser M, van der Meer J (2014) Estimation of density-dependent mortality of juvenile bivalves in the Wadden Sea. PLOS ONE 9(8):e102491

Assis J, Fragkopoulou E, Serrão EA, Araújo MB (2026) Oceanographic connectivity strongly restricts future range expansions of critical marine forest species. npj Bio- divers 5(1):10

Bakka H, Vanhatalo J, Illian JB, Simpson D, Rue H (2019) Non-stationary Gaussian models with physical barriers. Spat Stat 29:268–288

Barve N, Barve V, Jiménez-Valverde A, Lira-Noriega A, Maher SP, Peterson AT, Soberón J, Villalobos F (2011) The crucial role of the accessible area in ecological niche modeling and species distribution modeling. Ecol Model 222(11):1810–1819

Bonacich P (1987) Power and centrality: A family of measures. Am J Sociol 92(5):1170–1182

Botsford LW, Brumbaugh DR, Grimes C, Kellner JB, Largier J, O’Farrell MR, Ralston S, Soulanille E, Wespestad V (2009) Connectivity, sustainability, and yield: bridging the gap between conventional fisheries management and marine protected areas. Rev Fish Biol Fish 19(1):69–95

Brock V (1980) The geographical distribution of *Cerastoderma (Cardium) edule* (L.) and C. lamarcki (Reeve) in the Baltic and adjacent seas related to salinity and salinity fluctuations. Ophelia 19(2):207–214

Burdon D, Callaway R, Elliott M, Smith T, Wither A (2014) Mass mortalities in bivalve populations: A review of the edible cockle *Cerastoderma edule* (L.). Estuar Coast Shelf Sci 150:271–280

Carss DN, Brito AC, Chainho P, Ciutat A, de Montaudouin X, Fernández Otero RM, Filgueira MI, Garbutt A, Goedknegt MA, Lynch SA, Mahony KE, Maire O, Malham SK, Orvain F, van der Schatte Olivier A, Jones L (2020) Ecosystem services provided by a non-cultured shellfish species: The common cockle *Cerastoderma edule*. Mar Environ Res 158:104931

Cecino G, Valavi R, Treml EA (2021) Testing the influence of seascape connectivity on marine-based species distribution models. Front Mar Sci 8

Coscia I, Wilmes SB, Ironside JE, Goward-Brown A, O’Dea E, Malham SK, McDevitt AD, Robins PE (2020) Fine-scale seascape genomics of an exploited marine species, the common cockle *Cerastoderma edule*, using a multimodelling approach. Evol Appl 13(8):1854–1867

Cowen RK, Paris CB, Srinivasan A (2006) Scaling of connectivity in marine populations. Science 311(5760):522–527

Cowen RK, Sponaugle S (2009) Larval dispersal and marine population connectivity. Annu Rev Mar Sci 1:443–466

Csardi G, Nepusz T (2006) The igraph software package for complex network research. InterJournal Complex Syst 1695:1–9

Dabouineau L, Ponsero A (2011) Synthesis on biology of common European cockle *Cerastoderma edule*. HAL open archive, hal-00581394, version 1

de Montaudouin X, Grimault S, Grandpierre M, Garenne A (2021) Juvenile growth deficit as an early alert of cockle *Cerastoderma edule* mortality. Mar Ecol Prog Ser 679:85–99

DeAngelis DL, Mooij WM (2005) Individual-based modeling of ecological and evolutionary processes. Annu Rev Ecol Evol Syst 36:147–168

DHI (2019a) Development of mechanistic models: Mechanistic model for Limfjorden: Hydrodynamic model documentation. Technical Report 11822245, DHI

DHI (2019b) Development of mechanistic models: Mechanistic model for the North Sea. Hydrodynamic Model Documentation 11822245, DHI

DHI (2025) MIKE ECO lab user guide. Manual, DHI

Dolmer P, Frandsen R (2002) Evaluation of the Danish mussel fishery: suggestions for an ecosystem management approach. Helgol Mar Res 56(1):13–20

Dunic JC, Conner J, Anderson SC, Thorson JT (2025) The generalized gamma is a flexible distribution that outperforms alternatives when modelling catch rate data. ICES J Mar Sci 82(4):fsaf040

EMODnet Geology (2026) Seabed substrate 1:250 000. European Marine Observation and Data Network (EMODnet). Accessed September 2026

Erichsen AC, Birkeland M (2019) Development of mechanistic models: Mechanistic model for Limfjorden – hydrodynamic model documentation. Report Project No. 11822245, DHI

Estrada E, Bodin Ö (2008) Using network centrality measures to manage landscape connectivity. Ecol Appl 18(7):1810–1825

Eurostat (2026) Fisheries database. Statistical Office of the European Union

Fiskeristyrelsen (2026) Fiskeristatistik: dynamiske tabeller. Danish Fisheries Agency

Freeman LC (1979) Centrality in social networks conceptual clarification. Soc Netw 1(3):215–239

Freitas PS, Nielsen P, Petersen JK (2026) Bestandsvurdering og TAC for hjertemuslingefiskeri for sæsonen 2026–2027. Technical report, DTU Aqua

Freitas PS, Petersen JK (2025) Rådgivning om bestandsvurdering og TAC for hjertemuslingefiskeri for sæsonen 2025–2026. Technical Report 25–1014468, DTU Aqua

Freitas PS, Petersen JK, Madsen L, Jensen KT, Nielsen P, Joyce P, Agüera A, Olsen J, Krause KE, Saurel C (2023) Sustainable cockle fishery in the Limfjorden. DTU Aqua-rapport 439-2023, DTU Aqua, National Institute of Aquatic Resources, Nykøbing Mors, Denmark

Freitas PS, Saurel C, Hansen FT, Erichsen AC, Nielsen P, Olsen J, Petersen JK (2024a) The cockle fishery in the Limfjorden (COCKLE II). DTU Aqua Rapport 468–2024, DTU Aqua

Freitas PS, Olsen J, Petersen JK (2024b) Rådgivning om bestandsvurdering og TAC for hjertemuslingefiskeri for sæsonen 2024–2025. Technical Report 24–1008195, DTU Aqua

GEUS (2026) Geological Survey of Denmark and Greenland (GEUS). Seabed sediment map of Danish waters. Accessed September 2026

Gosselin LA, Qian PY (1997) Juvenile mortality in benthic marine invertebrates. Mar Ecol Prog Ser 146:265–282

Guillou J, Tartu C (1994) Post-larval and juvenile mortality in a population of the edible cockle *Cerastoderma edule* (L.) from northern brittany. Netherlands Journal of Sea Research 33(1):103–111

Hansen FT, Erichsen AC, Saurel C, Freitas PS (2024) Assessing the demographic connectivity of common cockles in a shallow estuary as a basis for fisheries management and stock protection efforts. Mar Ecol Prog Ser 731:293–313

Hartig F (2022) *DHARMa: Residual Diagnostics for Hierarchical (Multi-Level / Mixed) Regression Models*. R package

Heino J, Melo AS, Siqueira T, Soininen J, Valanko S, Bini LM (2015) Metacommunity organisation, spatial extent and dispersal in aquatic systems: patterns, processes and prospects. Freshw Biol 60(5):845–869

Hofmeister R, Burchard H, Bolding K (2009) A three-dimensional model study on processes of stratification and de-stratification in the Limfjord. Cont Shelf Res 29(11):1515–1524

Hui FKC, Vu Q, Hooten MB (2024) Spatial confounding in joint species distribution models. Methods Ecol Evol 15(10):1906–1921

Hunt HL, Scheibling RE (1997) Role of early post-settlement mortality in recruitment of benthic marine invertebrates. Mar Ecol Prog Ser 155:269–301

Ivell R (1981) A quantitative study of a *Cerastoderma*–*Nephthys* community in the Limnord, Denmark, with special reference to production of *cerastoderma edule*. J Molluscan Stud 47(2):147–170

Jensen K (1992) Dynamics and growth of the cockle, *Cerastoderma edule*, on an intertidal mudflat in the Danish Wadden Sea effects of submersion time and density. Neth J Sea Res 28(4):335–345

Kater BJ, Geurts van Kessel AJM, Baars JJMD (2006) Distribution of cockles *Cerastoderma edule* in the Eastern Scheldt: habitat mapping with abiotic variables. Mar Ecol Prog Ser 318:221–227

Kininmonth S, Weeks R, Abesamis RA, Bernardo LPC, Beger M, Treml EA, Williamson D, Pressey RL (2019) Strategies in scheduling marine protected area establishment in a network system. Ecol Appl 29(1):e01820

Kraan C, van der Meer J, Dekinga A, Piersma T (2009) Patchiness of macrobenthic invertebrates in homogenized intertidal habitats: hidden spatial structure at a landscape scale. Mar Ecol Prog Ser 383:211–224

Kristensen K, Nielsen A, Berg CW, Skaug H, Bell BM (2016) TMB: Automatic differentiation and Laplace approximation. J Stat Softw 70(5)

Lindgren F (2018) Spatially varying mesh quality

Lindgren F (2025) fmesher: Triangle meshes and related geometry tools. R package version 0.8.0

Lipcius RN, Burke RP, McCulloch DN, Schreiber SJ, Schulte DM, Seitz RD, Shen J (2015) Overcoming restoration paradigms: value of the historical record and metapopulation dynamics in native oyster restoration. Frontiers in Marine Science 2

Magalhães L, Freitas R, de Montaudouin X (2016) Cockle population dynamics: recruitment predicts adult biomass, not the inverse. Mar Biol 163(1):16

Malham SK, Hutchinson TH, Longshaw M (2012) A review of the biology of European cockles (*Cerastoderma* spp.). J Mar Biol Assoc UK 92(7):1563–1577

McGeady R, Lordan C, Power AM (2022) Long-term interannual variability in larval dispersal and connectivity of the Norway lobster (*Nephrops norvegicus*) around Ireland: When supply-side matters. Fish Oceanogr 31(3):255–270

Muenzel D, Critchell K, Cox C, Campbell SJ, Jakub R, Suherfian W, Sara L, Chollett I, Treml EA, Beger M (2023) Integrating larval connectivity into the marine conservation decision-making process across spatial scales. Conserv Biol 37(3):e14038

Mäkinen J, Numminen E, Niittynen P, Luoto M, Vanhatalo J (2022) Spatial confounding in Bayesian species distribution modeling. Ecography 2022(11):e06183. _eprint: https://onlinelibrary.wiley.com/doi/pdf/10.1111/ecog.06183

Nielsen P, Nielsen MM, McLaverty C, Kristensen K, Geitner K, Olsen J, Saurel C, Petersen JK (2021) Management of bivalve fisheries in marine protected areas. Mar Policy 124:104357

Nielsen P, Petersen JK (2019) Flat oyster fishery management during a time with fluctuating population size. Aquat Living Resour 32:22

Paciorek CJ (2010) The importance of scale for spatial-confounding bias and precision of spatial regression estimators. Stat Sci 25(1):107–125

Parada JM (2018) Validation of lateral visibility of the ligament as a characteristic for fast discrimination between juveniles of *Cerastoderma edule* and *C. glaucum* (Mollusca, Bivalvia). Nova Acta Cient Compostel Biol 25:1–8

Pastor A, Larsen J, Hansen FT, Simon A, Bierne N, Maar M (2021) Agent-based modeling and genetics reveal the Limfjorden, Denmark, as a well-connected system for mussel larvae. Mar Ecol Prog Ser 680:193–205

Pastor A, Ospina-Alvarez A, Larsen J, Hansen FT, Schourup-Kristensen V, Maar M (2023) A sensitivity analysis of mussel larvae dispersal in a Danish estuary based on a biophysical model. Reg Stud Mar Sci 68:103260

Peteiro LG, Woodin SA, Wethey DS, Costas-Costas D, Martínez-Casal A, Olabarria C, Vázquez E (2018) Responses to salinity stress in bivalves: Evidence of ontogenetic changes in energetic physiology on *Cerastoderma edule*. Sci Rep 8(1):8329

Piersma T, Koolhaas A, Dekinga A, Beukema JJ, Dekker R, Essink K (2001) Long-term indirect effects of mechanical cockle-dredging on intertidal bivalve stocks in the Wadden Sea. J Appl Ecol 38(5):976–990

Pineda J, Porri F, Starczak V, Blythe J (2010) Causes of decoupling between larval supply and settlement and consequences for understanding recruitment and population connectivity. J Exp Mar Biol Ecol 392(1):9–21

Pineda J, Reyns NB, Starczak VR (2009) Complexity and simplification in understanding recruitment in benthic populations. Popul Ecol 51(1):17–32

Prentice RL (1974) A log gamma model and its maximum likelihood estimation. Biometrika 61(3):539–544

Pritchard CE, Rimler RN, Rumrill SS, Emlet RB, Shanks AL (2016) Variation in larval supply and recruitment of *Ostrea lurida* in the Coos Bay estuary, Oregon, USA. Mar Ecol Prog Ser 560:159–171

R Core Team (2024) R: a language and environment for statistical computing. R Foundation for Statistical Computing, Vienna, Austria

Roberts DR, Bahn V, Ciuti S, Boyce MS, Elith J, Guillera-Arroita G, Hauenstein S, LahozMonfort JJ, Schröder B, Thuiller W, Warton DI, Wintle BA, Hartig F, Dormann CF (2017) Cross-validation strategies for data with temporal, spatial, hierarchical, or phylogenetic structure. Ecography 40(8):913–929

Robinson LM, Elith J, Hobday AJ, Pearson RG, Kendall BE, Possingham HP, Richardson AJ (2011) Pushing the limits in marine species distribution modelling: lessons from the land present challenges and opportunities. Glob Ecol Biogeogr 20(6):789–802

Rosenberg R, Hellman B, Johansson B (1991) Hypoxic tolerance of marine benthic fauna. Mar Ecol Prog Ser 79:127–131

Saint-Amand A, Lambrechts J, Hanert E (2023) Biophysical models resolution affects coral connectivity estimates. Sci Rep 13(1):9414

Schourup-Kristensen V, Larsen J, Maar M (2023) Drivers of hypoxia variability in a shallow and eutrophicated semi-enclosed fjord. Mar Pollut Bull 188:114621

Schulte DM, Burke RP, Lipcius RN (2009) Unprecedented restoration of a native oyster metapopulation. Science 325(5944):1124–1128

Sciascia R, Guizien K, Magaldi MG (2022) Larval dispersal simulations and connectivity predictions for Mediterranean gorgonian species: sensitivity to flow representation and biological traits. ICES J Mar Sci 79(7):2043–2054

Squartini T, Picciolo F, Ruzzenenti F, Garlaschelli D (2013) Reciprocity of weighted networks. Sci Rep 3(1):2729

Treml EA, Ford JR, Black KP, Swearer SE (2015) Identifying the key biophysical drivers, connectivity outcomes, and metapopulation consequences of larval dispersal in the sea. Mov Ecol 3(1):17

Treml EA, Halpin PN, Urban DL, Pratson LF (2008) Modeling population connectivity by ocean currents, a graph-theoretic approach for marine conservation. Landsc Ecol 23(1):19–36

van der Meer J, Folmer E (2023) A re-evaluation of the effects of mechanical cockle dredging in the Dutch Wadden Sea. J Appl Ecol 60(11):2497–2504

Vehtari A, Gelman A, Gabry J (2017) Practical Bayesian model evaluation using leave-one-out cross-validation and WAIC. Stat Comput 27(5):1413–1432

Watson JR, Siegel DA, Kendall BE, Mitarai S, Rassweiller A, Gaines SD (2011) Identifying critical regions in small-world marine metapopulations. Proc Natl Acad Sci USA 108(43):E907–E913

Watts DJ, Strogatz SH (1998) Collective dynamics of ‘small-world’ networks. Nature 393(6684):440–442

White JW, Caselle JE (2008) Scale-dependent changes in the importance of larval supply and habitat to abundance of a reef fish. Ecology 89(5):1323–1333

Wiles PJ, Van Duren LA, Häse C, Larsen J, Simpson JH (2006) Stratification and mixing in the Limfjorden in relation to mussel culture. J Mar Syst 60(1-2):129–143

Ysebaert T, Meire P, Herman PMJ, Verbeek H (2002) Macrobenthic species response surfaces along estuarine gradients: prediction by logistic regression. Mar Ecol Prog Ser 225:79–95

